# Ang II i.c.v. induces tau phosphorylation, gliosis, and cognitive decline

**DOI:** 10.64898/2026.12.14.773959

**Authors:** Sara M. Zarate, Udaykiran Vissa, Lakshmi Nadella, Ava M. Santner, Samantha R. Reasonover, Monica M. Santisteban

**Affiliations:** Department of Medicine, Division of Genetic Medicine and Clinical Pharmacology, Vanderbilt University Medical Center; Vanderbilt University; Vanderbilt Institute for Infection, Immunology, and Inflammation; Vanderbilt Memory and Alzheimer’s Center, Vanderbilt University Medical Center

**Author notes:** **CORRESPONDENCE:** Monica M. Santisteban, PhD, 2525 West End Ave, Suite 9500, Nashville, TN 37203.

## Abstract

**Background:** Alzheimer’s disease is characterized by cognitive impairment, amyloid deposition and hyperphosphorylation of the microtubule-associated protein tau. Given that hypertension is a major risk factor for AD and the prohypertensive hormone angiotensin II (Ang II) can activate kinases linked to tau pathology, we hypothesized that increased brain Ang II promotes tau phosphorylation and neuroinflammatory responses resulting in cognitive decline.

**Methods:** Male and female C57BL/6J mice received intracerebroventricular (i.c.v.) infusion of low-dose Ang II (6 ng/h) for 4 or 6 weeks or high-dose Ang II (60 ng/h) for 4 weeks. Blood pressure, cognitive function, gliosis, and tau phosphorylation were assessed. Double-transgenic sRA mice with chronic brain-specific activation of the renin-angiotensin system (RAS) were also evaluated.

**Results:** In the absence of hypertension, 4-week exposure to low-dose Ang II induced greater microgliosis in males while females exhibited increased astrocyte reactivity. Tau hyperphosphorylation was increased in a site- and region-specific manner with increased Akt activation in males. Extending low-dose Ang II exposure elicited learning deficits in males and impaired nest building in females. High dose Ang II increased blood pressure and produced similar sex-specific behavior deficits. All sRA mice developed hypertension, learning deficits, and impaired nest building.

**Conclusions:** Brain Ang II can initiate AD-related pathological changes in both the presence and absence of hypertension. Detection of gliosis and tau phosphorylation prior to overt cognitive deficits identifies a progression from molecular pathology to functional decline, linking brain RAS to AD pathogenesis. Therefore, central Ang II signaling represents a potential early therapeutic target to limit AD-related pathology.

## INTRODUCTION

Alzheimer’s disease (AD), the most common form of dementia, is characterized by progressive memory loss with accumulation of amyloid β plaques and neurofibrillary tau tangles.^1,2^ Considering that nearly 57 million people are affected by AD globally^3^ and treatment options remain limited, there is an urgent need to investigate how known AD risk factors contribute to disease initiation and progression. Recent clinical practice guidelines reinforced that hypertension is major modifiable risk factor for AD and related dementias, emphasizing blood pressure management as a preventative strategy.^4^ Particularly, hypertension is associated with tau pathology, while the association with amyloid-β is less consistent.^5,6^ Despite the well-established association between hypertension and dementia risk, the link between hypertension and AD-related pathology remains poorly understood.

Although antihypertensive medications broadly reduce the risk of dementia, controversy remains as to which drug classes offer greater protection. Notably, several comparative studies identified renin angiotensin system (RAS) targeting drugs e.g. angiotensin receptor blockers (ARBs) and angiotensin converting enzyme inhibitors, as more efficacious than other antihypertensives.^7–10^ Among RAS targeting drugs, blood-brain barrier penetrant drugs seem to confer greater memory protection compared to those that are not blood-brain barrier penetrant.^7^ Together, these observations suggest that brain-specific RAS signaling may contribute to cognitive decline.

In line with this rationale, a growing number of preclinical studies indicate that angiotensin II (Ang II) the major effector of RAS can induce neuroinflammation^11^, activate kinases implicated in tau phosphorylation^12,13^ and increase pathological tau phosphorylation.^14–16^ To this point, we previously demonstrated that chronic Ang II exposure in male mice increased systolic blood pressure and induced tau phosphorylation with concomitant cognitive impairment.^16^ Consequently, it remains unclear whether Ang II signaling directly contributes to AD-relevant tau phosphorylation or whether these effects arise secondary to hypertension induced vascular and inflammatory injury.

To this end, we tested the hypothesis that brain Ang II can directly induce tau phosphorylation and cognitive decline independently of blood pressure elevation. Herein, we report that central infusion of Ang II in male and female mice induced sex-specific cognitive impairment, glial activation, and tau phosphorylation, even in the absence of elevated blood pressure. Together, these data demonstrate that brain Ang II, independent of blood pressure elevation, is sufficient to initiate AD-relevant pathological changes; thus, establishing a link between hypertension-associated RAS signaling and dementia risk.

## METHODS

### Animals

All procedures were approved by the Institutional Animal Care and Use Committee of Vanderbilt University Medical Center. Both male and female mice aged 3-4 months at the start of experiments from the following strains were used: C57BL/6J (common name: wild type) and double transgenic “sRA” mice expressing human renin under neuronal synapsin promoter (sR+) and human angiotensinogen under its own promoter (A+)^17^, resulting in a brain specific upregulation of the RAS.^18^ A+ and sR+ strains were kindly gifted by Dr. Curt Sigmund (Medical College of Wisconsin). Non-transgenic littermates were used as the wild-type controls for sRA experiments, and single transgenic mice were kept for breeding purposes only. Due to the high mortality of double transgenic sRA mice between birth and weaning,^19^ breeding cages were provided optional access to 0.9% NaCl to support sodium balance in pre-weanling pups and increase their survival (**SF. 8A**).^20^ All mice were randomized into treatment groups and group housed by treatment. Mice were on a 12 h light-dark cycle, temperature and humidity were controlled, and food and water were provided ad libitum.

### Intracerebroventricular Infusion

Osmotic minipumps (Alzet, Model 1004 and Model 1006) were primed with either sterile 0.9% saline or angiotensin II (Millipore Sigma, A9525) and fitted with an intracerebroventricular (i.c.v.) cannula (Alzet, Brain Infusion Kit 3). Three experimental paradigms were used 1) low dose Ang II (6 ng/h) infused for 4 weeks, 2) low dose Ang II (6 ng/h) infused for 6 weeks, and 3) high dose Ang II (60 ng/h) infused for 4 weeks. Coordinates for i.c.v. cannula placement relative to bregma were -0.5 mm caudal, -1.0 mm lateral, and -2.3 mm ventral from the surface of the skull.^21^ Postoperative pain and discomfort were managed with meloxicam (0.2 mg/kg s.c.) given once daily for 3 days.

### Blood Pressure

All systolic blood pressure (SBP) recordings were measured by tail-cuff plethysmography (Hatteras, Multi-Channel Blood Pressure Analysis System, MC4000). Wild-type mice were acclimated to the procedure the week prior to osmotic pump implantation. Following a 3-day recovery period, blood pressure was measured twice weekly throughout the remainder of the experiment. Transgenic sRA mice began blood pressure acclimation at 10 weeks of age and were monitored twice weekly throughout the study without interruption. The average SBP for each mouse across 8-10 successful recordings was used for statistical analysis. Blood pressure measurements that were either unsuccessful or considered an outlier (± 1.5 SD from session mean) were excluded.

### Behavioral Testing

During the final week of the study, mice underwent a behavioral battery to assess spatial working memory (Y-maze), recognition memory (novel object recognition), spatial learning and memory (Barnes maze), and activities of daily living (nest building). Tests were performed on consecutive days in order of increasing aversiveness and analyzed using AnyMaze software (Stoelting). Spatial working memory was quantified by spontaneous alternation behavior in the Y-maze, recognition memory by novel object discrimination, spatial learning and memory by Barnes maze acquisition and probe trial performance, and nest-building behavior using the Deacon nest score^22^ and a composite nesting score. Detailed behavioral protocols and outcome calculations are provided in the Supplemental Methods.

### Assessment of Tau Phosphorylation and Glial Reactivity

#### Tissue Collection

Mice were randomly assigned to either biochemical or immunohistochemical analyses. For Western blot, mice were deeply anesthetized with isoflurane and rapidly decapitated. Brain regions were dissected, flash-frozen in liquid nitrogen, and stored at - 80°C until homogenization. For immunohistochemical assessment of glial reactivity, mice were deeply anesthetized with isoflurane and transcardially perfused with ice-cold 1X PBS followed by ice-cold 4% paraformaldehyde (PFA). Brains were removed and post-fixed overnight in 4% PFA before transfer to 0.1M PB and storage at 4°C until sectioning.

#### Western Blot

Cortex and hippocampus were isolated from WT mice and homogenized in 500 μl and 300 μl RIPA buffer (50 mM Tris-HCL pH 8.0, 150 mM NaCl, 0.5% Deoxycholic acid, 0.1% SDS, 1 mM EDTA, 1% IGEPAL CA-630) with protease (Complete mini-EDTA free, Millipore Sigma Cat: 11836170001) and phosphatase (PhosSTOP, Millipore Sigma Cat: 4906845001, 500 mM NaF, and 54 mM Na_3_VO_4_) inhibitors, respectively. Homogenized brain samples were then centrifuged at 12,000 rpm (13.8K g) at 4°C; the supernatant was collected and stored long-term at -80°C. Cortex and hippocampus sample concentrations were determined by detergent compatible (DC) colorimetric protein assay (BioRad, Cat: 5000112). Equal volumes and concentrations of protein were mixed with Laemmli sample buffer and boiled for 5 min at 95°C. 30 μg of total protein for cortex and hippocampal samples were run on 10% Novex Tris-Glycine gels and then transferred to PVDF membranes. Membranes were blocked for 1 h at room temperature (RT) with 5% non-fat powdered milk in TBST (1X TBS [20mM Tris base, 150mM NaCl, pH 7.6]/0.1% Tween-20) and then incubated for 24-48 h in primary antibodies to detect tau, pTau, or kinases (**Supplemental Table 1**). Membranes were washed with TBST 3 times for 5 min each and incubated in secondary antibody for 1 h at RT. Protein bands were visualized with Western ECL Substrate (BioRad, Cat: 1705061)) or SuperSignal Western Blot Substrate (ThermoFisher Scientific, Cat: A45916) using an iBright Imaging System (ThermoFisher Scientific). Densitometric analysis was performed in Fiji. All proteins and phospho-proteins were probed on separate membranes and normalized to their respective β-actin loading controls. Normalized values were then expressed as a ratio of phospho-protein/total protein, e.g. pTau/Total Tau.

#### Immunohistochemistry

Coronal hippocampal sections (40 μm) were sectioned using a vibrating microtome from the brains of WT and sRA mice. Free-floating sections were stored in 0.1 M PB at 4°C or storage solution at -20°C until selected for staining. Three anterior hippocampal sections from each mouse were permeabilized in 0.5% Triton X-100 in 1X PBS for 45 min at room temperature and blocked in 5% normal donkey serum + 0.1% Triton X-100 for 1 h before overnight incubation at 4°C with primary antibodies for Iba1 to detect microglial or GFAP to detect astrocytes (**Supplemental Table 1**). Sections were washed 3 times in PBS prior to incubation in either goat anti-rabbit 488 or goat anti-rabbit 595 (**Supplemental Table 2**) for 1 h at RT. Sections were then mounted on slides with VectaShield Hardset mounting media with DAPI (Vector Labs). Cortical and hippocampal microglia images were taken with a Zeiss LSM780 confocal microscope equipped with a 20X Apochromat objective lens. Whole brain section images for astrocyte GFAP staining were taken by the VUMC Digital Histology Shared Resource on an Apiro Versa 200 (Leica) with a 10X objective lens. All imaging parameters were maintained throughout imaging experiments. Microglial cell density and area fraction were quantified in both the cortex and hippocampus using FIJI. Astrocyte area fraction was quantified only in the hippocampus, as GFAP immunoreactivity was minimal in the cortex.

### Statistical Analysis

Sample size was calculated using a standard power analysis test (80% power and α = 0.05) based on Cohen’s *d* standardized effect sizes. To minimize experimenter bias, data analysis was automated with software according to fixed parameters or performed by a blinded experimenter. Statistical tests were performed with Prism 10.5.2 (GraphPad). All datasets were tested for normality (Shapiro-Wilk test), prior to hypothesis testing. Datasets comparing two groups were analyzed by a two-tailed unpaired t-test for normal data or a Mann-Whitney test for nonparametric data. Datasets comparing groups over time were analyzed by a mixed-effect ANOVA with post-hoc Tukey multiple comparison test. Tests used for each panel are indicated in the figure legends. Data are presented as mean ± SEM. For rigor and reproducibility, all experiments were repeated in three independent cohorts and then pooled based on treatment group for analysis.

## RESULTS

### Four-week exposure to low dose Ang II i.c.v. elicits minimal cognitive impairment

We first investigated whether brain Ang II could induce cognitive decline in male and female mice. To test this, C57BL/6 WT mice were implanted with subcutaneous osmotic minipumps equipped with a cannula for intracerebrovascular (i.c.v.) delivery of either saline or low dose Ang II (6ng/h) for 4 weeks (**Fig. 1A**). Systolic blood pressure (SBP) was assessed at baseline and monitored throughout the 4-week infusion period, with no increase observed in either male or female Ang II-treated mice (**Fig. 1B**). To confirm cannula placement, drinking behavior was assessed during the first 2 weeks of Ang II infusion, and Ang II mice demonstrated an increase in drinking behavior (**SF. 1A**) consistent with previous reports on the effects of i.c.v Ang II.^23,24^

**Figure 1.**
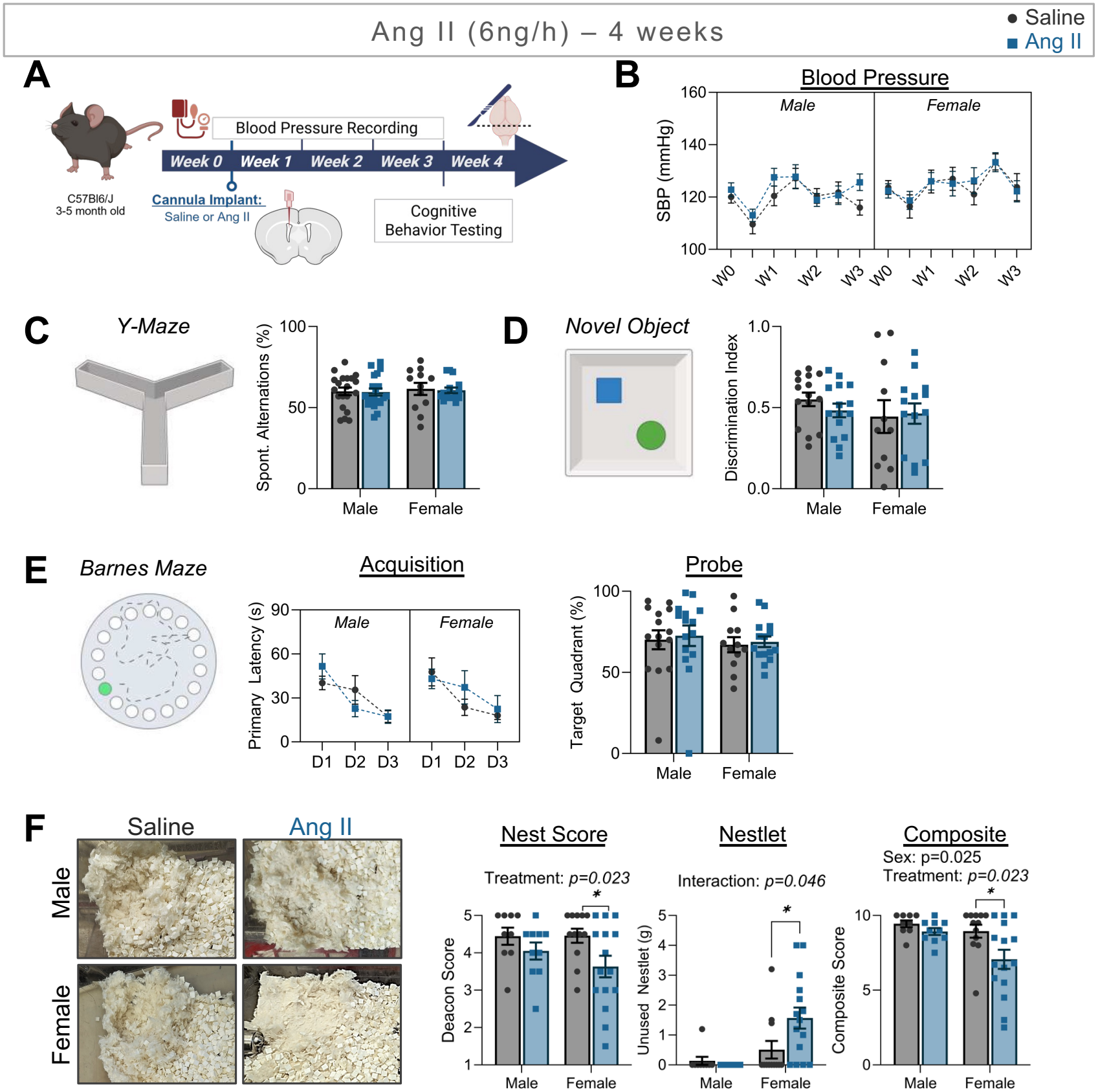
Four-week exposure to low-dose Ang II i.c.v. induces mild behavioral alterations in the absence of hypertension. A) Experimental design. Male and female C57BL/6 mice received saline or Ang II (6 ng/h) via i.c.v. osmotic minipumps for 4 weeks. B) Systolic blood pressure (SBP) remained unchanged across sexes and treatment groups throughout the infusion period. C-D) Spatial working memory assessed by Y-maze spontaneous alternation (C) and recognition memory assessed by novel object recognition (D) were unaffected by Ang II treatment. E) Spatial learning and memory during Barnes maze acquisition (*left*) and probe testing (*right*) were not impaired following 4 weeks of low-dose Ang II exposure. F) Representative nest building images. Ang II mice exhibited reduced nest quality, increased untorn nestlet material, and a lower composite nest-building score, with deficits more pronounced in female mice. All graphs are mean ± SEM. P-values for panels B and E (*left*) were determined by three-way ANOVA (Sex × Treatment × Time). P-values for panels C, D, E (*right*), and F were determined by two-way ANOVA (Sex × Treatment) and Bonferroni post hoc test. Males: n = 20 saline, 20 Ang II; females: n = 12 saline, 15 Ang II.

Cognitive performance was evaluated using spatial memory-dependent maze tasks, novel object recognition testing, and assessment of species-typical nest-building behavior. Neither sex exhibited Ang II-induced deficits in spontaneous alternation during Y-maze testing (**Fig. 1C**), despite female mice demonstrating a greater number of arm entries and increased distance traveled compared with males, regardless of treatment (**SF. 1B**). No differences in object discrimination (**Fig. 1D**), exploration time, or distance travelled (**SF. 1C**) were observed during novel object recognition testing.

Neither male nor female Ang II mice demonstrated differences in primary latency (**Fig. 1E**) or escape latency (**SF. 1D**) during Barnes maze acquisition. For probe testing, the time spent in the target quadrant was not affected by time or sex; however, the number of errors was significantly higher in females, regardless of treatment (**SF. 1D**). In contrast, nest quality was decreased in both Ang II males and females, with female Ang II mice using less nestlet compared to saline females or Ang II males. (**Fig 1F**), contributing to a decrease in composite nest building score.

### Low dose Ang II i.c.v. induces sex-specific neuroinflammatory responses

Since Ang II has known neuroinflammatory actions^25^ and microglia and astrocytes also express AT1R,^26,27^ we next examined the extent to which low dose Ang II exposure could induce glial reactivity. Coronal brain sections were collected and stained for either microglial (**Fig 2A and B**) or astrocyte reactivity (**Fig 2C**). Ang II mice demonstrated a significant increase in microglial area and count in the cortex (**Fig 2A**), with post hoc analysis indicating that the increase is more predominant in male mice. In the hippocampus, neither male nor female mice demonstrated a significant increase in microglial count (**Fig 2B**). Conversely, only Ang II females demonstrated a significant increase in astrocyte reactivity in the ipsilateral HPC compared to Ang II males (**Fig 2C**). In the contralateral HPC we also found a female specific baseline elevation of GFAP expression.

**Figure 2.**
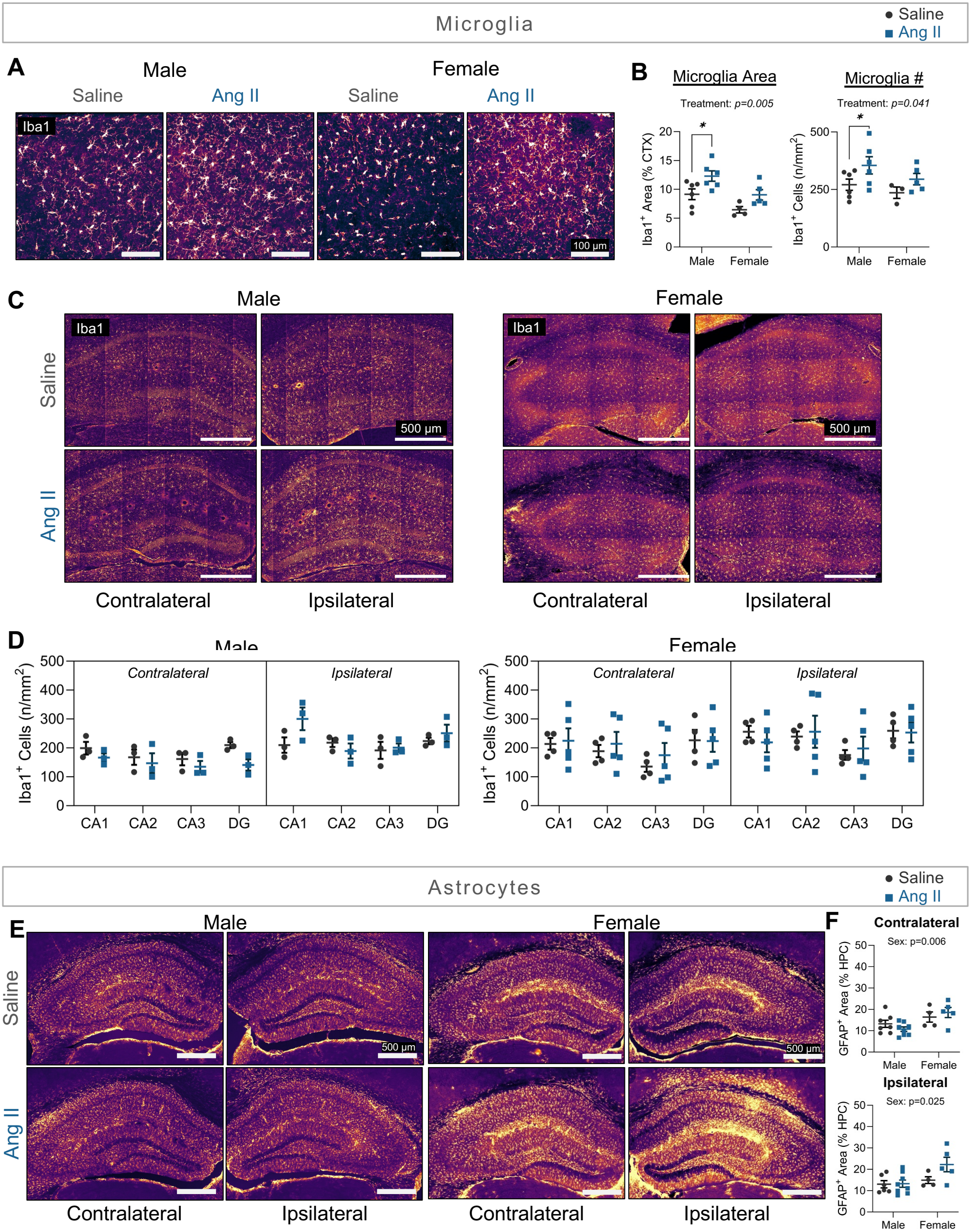
Low-dose Ang II i.c.v. induces neuroinflammation. A) Representative confocal images of Iba1^+^ microglia in the cortex. Scale bar = 100 μm. B) Quantification of Iba1^+^ area and cell count in the cortex. C) Representative Iba1^+^ HPC images from male and female mice. Scale bar = 500 μm. D) Iba1^+^ cell count from HPC subregions. E) Representative images of GFAP immunoreactivity in the hippocampus. Scale bar = 500 μm. F) Quantification of GFAP^+^ area in the contralateral (*left*) and ipsilateral (*right*) hippocampus relative to cannula placement. All graphs are mean ± SEM. P-values were determined by two-way ANOVA (Sex × Treatment) and Bonferroni post hoc test. Males: n = 6 saline, 7 Ang II; females: n = 4 saline, 5 Ang II.

### Low dose Ang II induces sex-specific tau phosphorylation

Cortex (**Fig 3A**) and hippocampus (HPC; **Fig 3B**) were isolated from male and female Ang II mice to examine tau phosphorylation at AD-relevant phosphorylation sites including T181, S199, S202, T205, T231, and S404.^28^ In the cortex **(Fig 3A)**, phosphorylation at S199 and T205 was increased in both male and female Ang II mice, while only Ang II females exhibited an increase in T181 phosphorylation. Interestingly, there was a sexually dimorphic effect observed in S202, with increased phosphorylation in male Ang II-treated mice but a decrease in S202 phosphorylation for female Ang II-treated mice. The ipsilateral HPC **(Fig 3B)** also demonstrated sex-specific and site-specific phosphorylation patterns. Phosphorylation at sites S202, T231, and S404 were increased for both male and female Ang II mice; while only female mice demonstrated an increase in phosphorylation at T181, S199, and T205.

**Figure 3.**
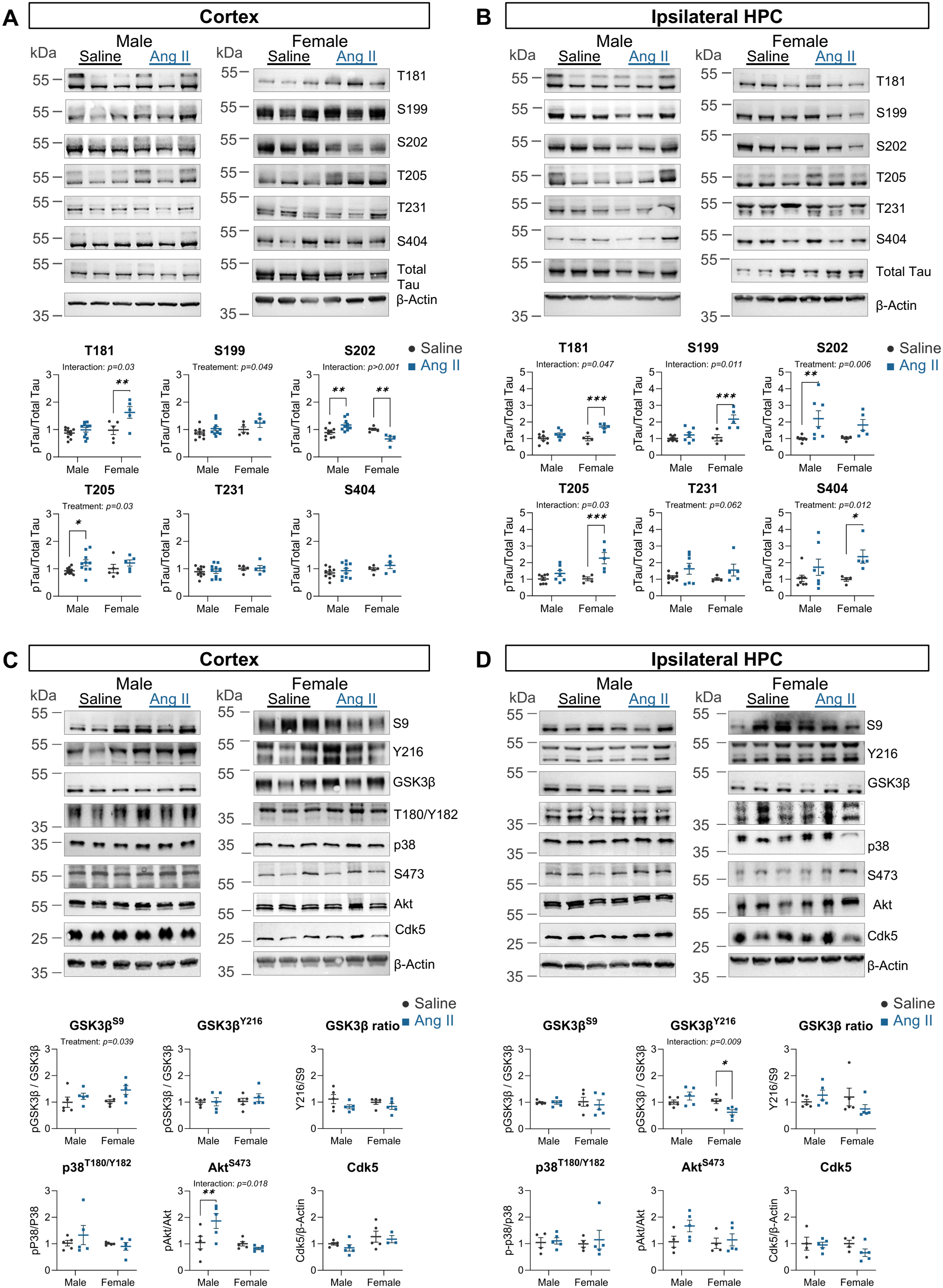
Low-dose Ang II i.c.v. induces region-, site-, and sex-specific tau phosphorylation. A-B) Representative Western blots from the cortex (A) and ipsilateral HPC (B) of male and female mice probed for quantification of tau phosphorylation at T181, S199, S202, T205, T231, and S404. Phosphorylated tau and total tau levels were normalized to β-actin, then p-tau to total tau ratio was determined and expressed relative to saline controls. C-D) Representative Western blots from the cortex (C) and ipsilateral HPC (D) of male and female mice probed for quantification of kinase activation. For GSK3B, p38, and Akt phosphorylated kinase and total kinase levels were normalized to β-actin, then p-kinase to total kinase ratio was determined and expressed relative to saline controls. For Cdk5, kinase expression was normalized to β-actin, then the ratio of Cdk5 to β-actin was determined and expressed relative to saline controls. All graphs are mean ± SEM. P-values were determined by two-way ANOVA (Sex × Treatment) and Bonferroni post hoc test. Males: n = 10 saline, 10 Ang II; females: n = 4 saline, 5 Ang II

We next sought to assess the relative contributions of known kinases involved in tau phosphorylation that are activated by AT1R signaling.^15,29,30^ Thus, we probed cortical and HPC lysates for GSK3β, p38 MAPK, Akt, and Cdk5 activation. In the cortex, phosphorylation of GSK3β at the inhibitory S9 residue was increased for Ang II males and females; whereas GSK3β activation at Y216 remained unchanged, suggesting attenuation rather than enhancement of GSK3β activity. While activation for p38 and Cdk5 was unaffected across sexes, we found a sex-specific increase in Akt activation in the cortex of male Ang II mice (**Fig 3C**). In the HPC, we found a sex-specific decrease in GSK3β activation for Ang II females, but no change in GSK3β inactivation. Like the cortex, p38 and Cdk5 were not increased for either Ang II males or females. We also identified a trend towards an increase in Akt phosphorylation in male Ang II mice similar to the CTX, although the HPC did not reach significance (**Fig 3D**). Together, these data indicate that low-dose i.c.v. Ang II induces sex-specific patterns of tau phosphorylation associated with region-specific alterations in kinase signaling, identifying Akt as the likely driver of tau phosphorylation in male mice.

Collectively, these findings demonstrate that low-dose Ang II induces subtle cognitive behavior deficits, sexually-dimorphic gliosis, pathological tau hyperphosphorylation, and region-specific changes in kinase signaling in the absence of elevated blood pressure; uncoupling Ang II signaling from blood pressure dynamics.

### Sex-specific cognitive deficits emerge with increasing brain Ang II burden

Since 4-week exposure to low dose Ang II i.c.v induced gliosis and tau phosphorylation, without robust cognitive impairment, we next asked whether increasing the duration or dose of Ang II exposure would elicit cognitive deficits. To this end, male and female mice received either low dose Ang II for 6-weeks (**Fig 4A**) or high dose Ang II for 4-weeks (**SF. 6A**).

**Figure 4.**
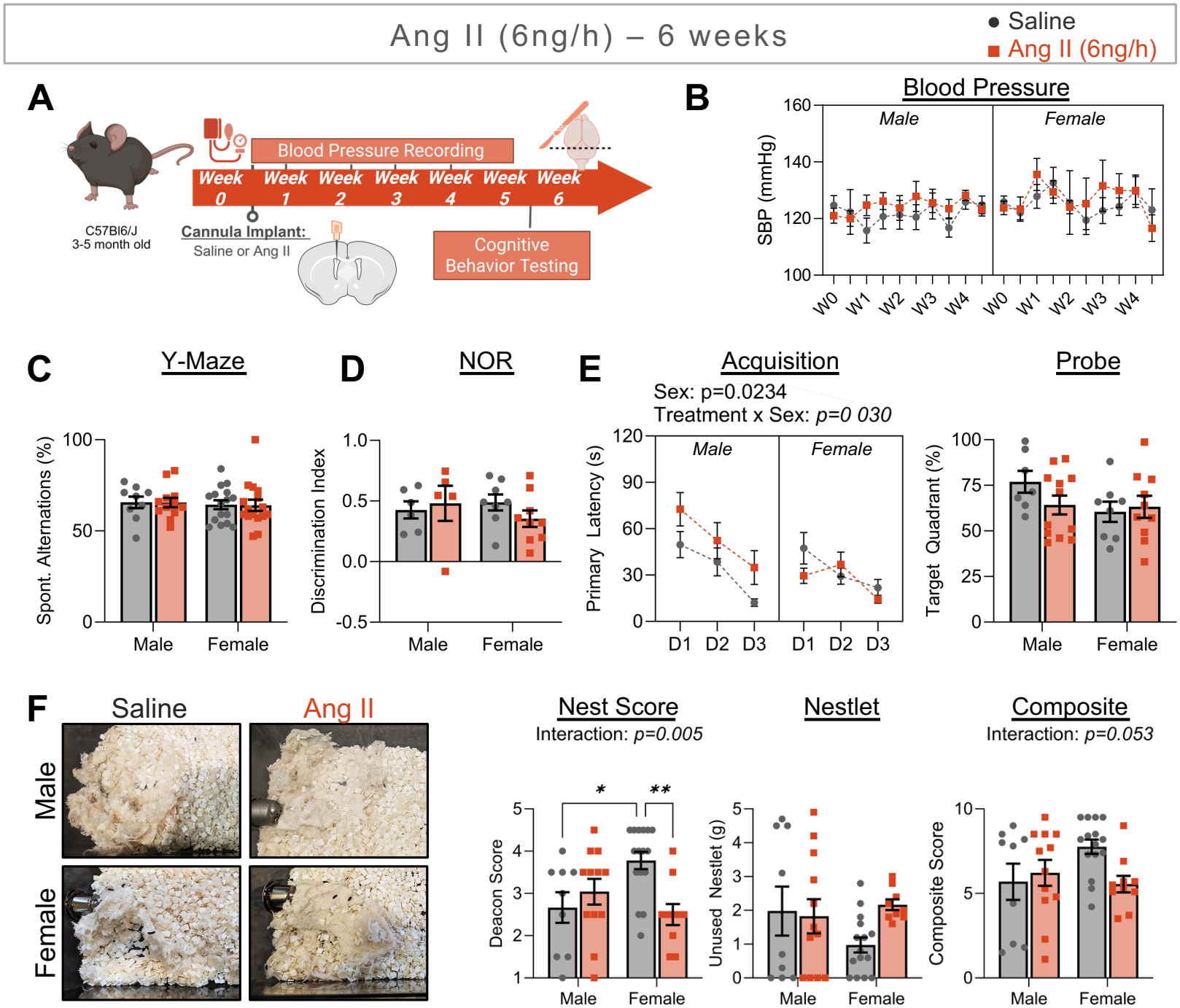
Six-week exposure to low-dose Ang II i.c.v. reveals sex-specific behavioral vulnerability in the absence of hypertension. A) Experimental design. Low dose Ang II (6ng/h) was infused i.c.v. for 6-weeks. B) No changes in SBP across groups. C-D) No changes detected in spontaneous alternations (C) or object discrimination (D). E) Primary latency was impaired across acquisition days in low dose Ang II males, but probe trial was unaffected. F) Representative nest building images. Low dose Ang II specifically decreased nest building score and composite score in females. All graphs are mean ± SEM. P-values for panels B and E (*left*) were determined by three-way ANOVA (Sex × Treatment × Time). P-values for panels C, D, E (*right*), and F were determined by two-way ANOVA (Sex × Treatment) and Bonferroni post hoc test. Males: n = 9 saline, 12 Ang II; females: n = 16 saline, 16 Ang II.

Consistent with our previous observations (**Fig 1B**), 6-week exposure to low dose Ang II did not alter SBP across groups (**Fig 4B**). Similarly, spontaneous alternations (**Fig 4C**), discrimination index (**Fig 4D**) and locomotor activity (**SF. 6A-B**) were unaltered in male and female Ang II mice. Despite this, male Ang II mice demonstrated a sustained increase in primary latency during Barnes maze acquisition (**Fig 4E**), that did not extend to escape latency (**SF. 6C**). Yet spatial memory recall during the probe phase remained intact (**Fig 4E**). Finally, prolonged exposure to Ang II altered nest building lowered nest quality score, increased the amount of untorn nestlet, reducing composite nest building score only in female mice (**Fig 4F**).

In contrast to low-dose Ang II, increasing the dose of Ang II elevated SBP in both male and female mice. Interestingly, females demonstrated a steady increase in SBP across the 4-week exposure while male demonstrated an early rise that leveled off within 2 weeks (**SF. 7B**). High dose Ang II did not alter spontaneous alternations, discrimination index, or locomotor activity (**SF. 7C-D**). During Barnes maze, primary latency and escape latency during the acquisition phase were significantly affected by sex (**SF. 7E**). Although we identified an effect of treatment over time for primary latency and an effect of sex by treatment for escape latency, post hoc testing did not reveal between group differences at any time point for either parameter. Furthermore, the time spent in the target quadrant and the number of errors made during probe were unaffected by high dose Ang II in either males or females. For nest building, we found a consistent effect of sex across nest quality, nestlet remaining, and composite score; with a modest effect of treatment across sexes that did not reach significance (**SF. 7F**).

Taken together, these findings indicate that prolonged Ang II exposure is required to elicit cognitive deficits, as extending treatment from 4 to 6 weeks produced impairments in Barnes maze testing that were not replicated by increasing the dose alone.

### Chronic brain RAS activation induces cognitive deficits and neuroinflammation in the absence of tau pathology

Because 6-week low-dose Ang II exposure induced sexually dimorphic cognitive deficits, we next investigated whether chronic endogenous activation of brain RAS would elicit similar cognitive outcomes. Double-transgenic sRA mice were generated by crossing neuron-specific human renin-expressing mice (sR) with human angiotensinogen-expressing mice (A), resulting in sustained brain-specific RAS activation and increased central Ang II production (**Fig 6A**).^17^ Because reduced serum sodium concentrations may be implicated in the high mortality rate associated with sRA pups,^19^ all breeding cages, dams, and pre-weanling pups were offered optional access to 0.9% NaCl.^20^ Notably this intervention improved sRA pup survival and restored offspring ratios to the expected distribution (**SF. 8A**). Beginning at 11 weeks of age, both male and female sRA mice demonstrated a genotype specific increase in SBP (**Fig 6B**), as has been previously reported.^19,31^

Despite elevated blood pressure, sRA mice did not exhibit impairments in spontaneous alternations during Y-maze testing (**Fig 5C**), object discrimination during novel object recognition testing (**Fig 5D**), or locomotor activity (**SF. 8B and C**), similar to our observations with i.c.v. Ang II. All sRA mice showed a persistent increase in primary latency during the acquisition phase of testing (**Fig. 5E**), with no significant difference in escape latency (**SF. 8D**). During the probe trial, sRA mice spent less time in the target quadrant compared with littermate controls (**Fig 5E**), with no change in the number of errors (**SF. 8D**). Nest building quality was differentially affected by sex and genotype (**Fig 5F**). Specifically, only sRA females built consistently poorer quality nests compared to WT littermates, although both male and female sRA mice left more nestlet unused following testing. Consistent with these findings, composite nest building score was more severely impaired in sRA females. Together, these findings demonstrate that chronic brain-specific RAS activation produces deficits in spatial learning and memory as well as goal-directed behavior, with females exhibiting greater cognitive vulnerability than males.

**Figure 5.**
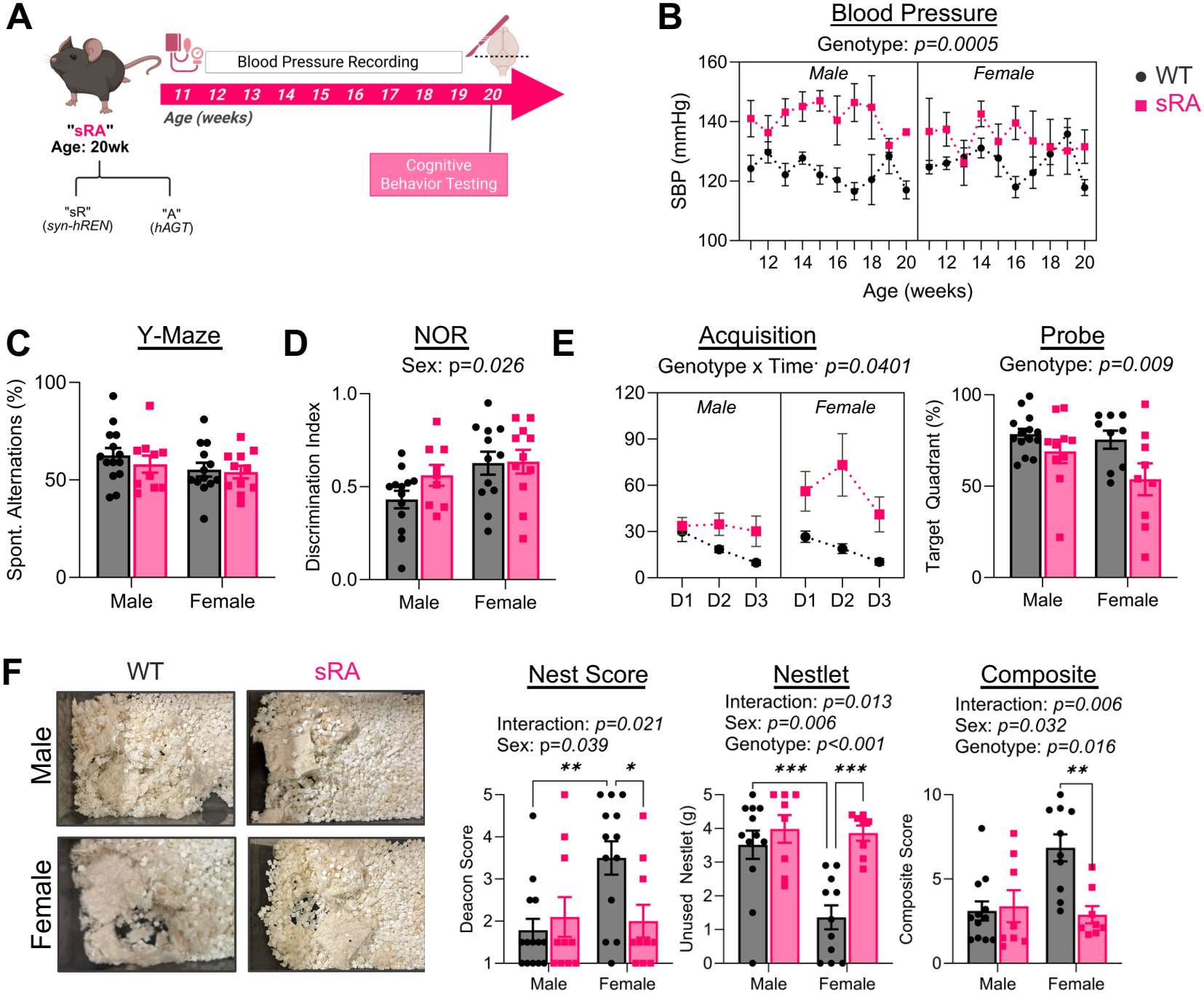
Chronic brain RAS activation induces hypertension and cognitive impairment. A) Experimental design. “sR+” mice were crossed with “A+” mice to generate double transgenic sRA mice and wild-type littermates. B) Male and female sRA mice exhibited elevated systolic blood pressure beginning at 11 weeks of age. C-D) Spatial working memory assessed by Y-maze spontaneous alternation (C) and object recognition memory (D) were unaffected by genotype. E) Male and female sRA mice demonstrated impaired spatial learning during Barnes maze acquisition (*left*) and reduced target quadrant time during the probe trial (*right*). F) Representative nest building images. Nest-building score, the amount of unused nestlet and composite score were all significantly affected by genotype and sex with female sRA mice demonstrating the lowest scores. All graphs are mean ± SEM. P-values for panels B and E (*left*) were determined by three-way ANOVA (Sex × Genotype × Time). P-values for panels C, D, E (*right*), and F were determined by two-way ANOVA (Sex × Genotype) and Bonferroni posthoc test. Males: n = 10 WT, 14 sRA; females: n = 13 WT, 11 sRA.

To determine whether these behavioral deficits were accompanied by AD-related pathological changes, we next examined glial reactivity (**Fig 6A and B**) and tau phosphorylation (**Fig 6C and D**), as we did above. sRA mice demonstrated a genotype-specific increase in Iba1^+^ area within the cortex, indicating enhanced microglial reactivity (**Fig 6A**). In contrast, microglial cell number was not significantly altered by genotype, yet male sRA mice showed a trend toward increased microglial count relative to littermate controls. Furthermore, neither male nor female sRA mice demonstrated an increase in astrocyte reactivity (**Fig 6B**).

**Figure 6.**
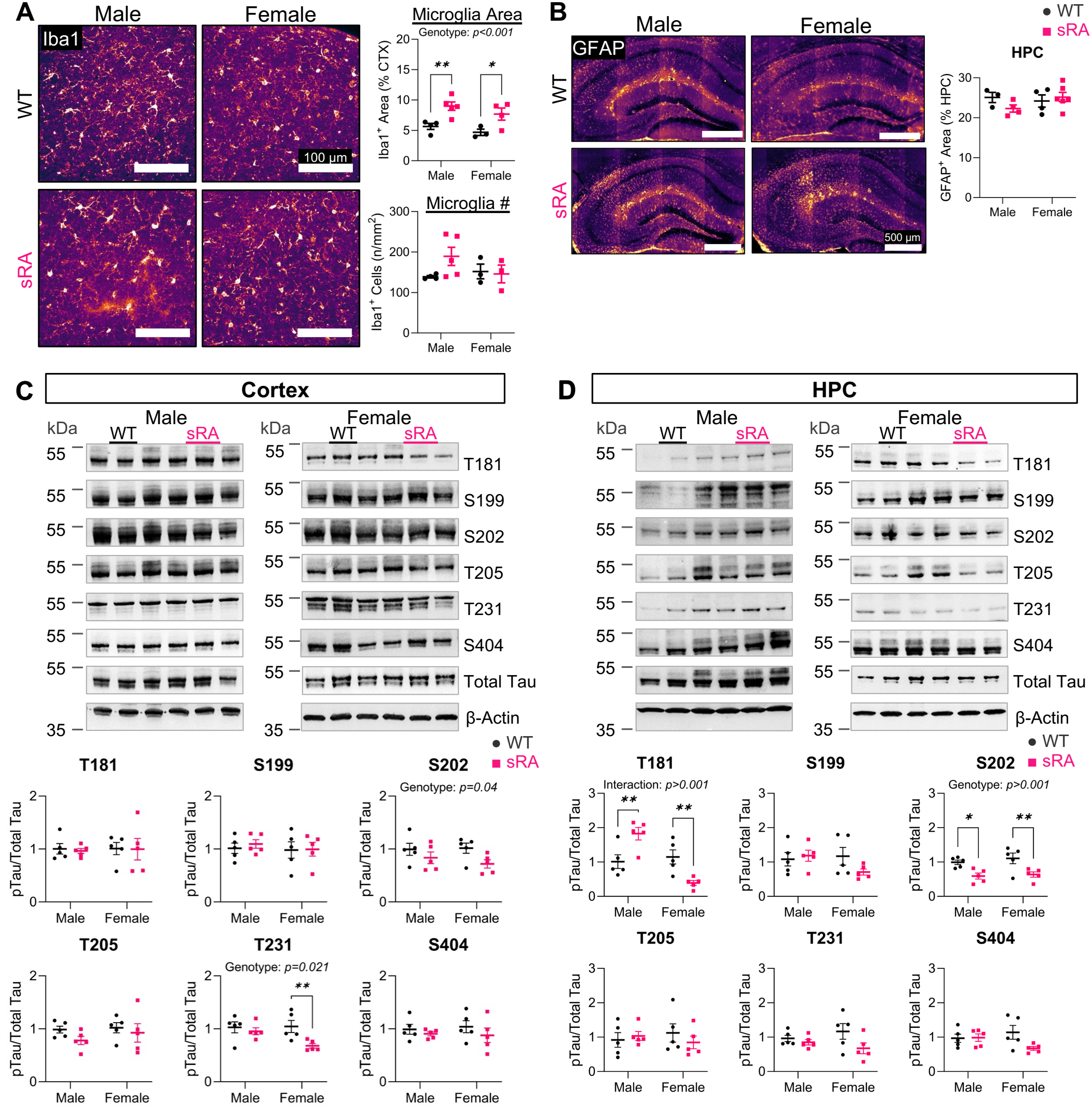
Chronic brain RAS activation does not induce cortical tau hyperphosphorylation despite microglial activation. A) Confocal images of Iba1^+^ cortical microglia. Comparison of Iba1^+^ area and cell count in the cortex of sRA mice. B) Representative fluorescent images of GFAP^+^ staining in the HPC of sRA mice. Comparison of GFAP^+^ area in the HPC. C-D) Representative Western blots from the cortex (C) and HPC (D) of WT and sRA mice. Quantification of tau phosphorylation at T181, S199, S202, T205, T231, and S404. Phosphorylated tau and total tau levels were normalized to β-actin and p-tau to total tau ratios were determined and expressed relative to WT controls. All graphs are mean ± SEM. P-values were determined by two-way ANOVA (Sex × Genotype) and Bonferroni post hoc test. Males: n = 5 WT, 5 sRA; females: n = 5 WT, 5 sRA.

Despite the presence of cognitive deficits and increased microglial reactivity, we did not detect robust tau phosphorylation in either the cortex (**Fig 6C**) or hippocampus (**Fig 6D**). In the cortex, S202 and T231 demonstrated genotype specific decreases in phosphorylation (**Fig 6C**) with only S202 demonstrating a similar decrease in the hippocampus (**Fig 6D**). Interestingly, T181 was increased in the hippocampus of sRA males but was decreased in females (**Fig 6F**). Collectively, these findings indicate that chronic endogenous activation of the brain RAS is sufficient to induce hypertension, cognitive deficits, and microglial reactivity, but does not recapitulate the tau hyperphosphorylation phenotype observed following acute i.c.v. Ang II infusion.

## DISCUSSION

Here we show that Ang II, in the absence of blood pressure elevation, induces sex-specific tau phosphorylation, cognitive impairment, and gliosis. We further identify Akt as a candidate kinase pathway promoting pathological tau phosphorylation in male mice. The candidate kinase promoting tau phosphorylation in female mice was not identified. Together, these findings suggest that central Ang II signaling directly contributes to cognitive impairment independent of the profound cardiovascular dysfunction associated with hypertension.

Because elevated blood pressure induces vascular dysfunction that can independently alter brain function,^32,33^ it is difficult to isolate the actions of central Ang II signaling from those that are secondary to hypertension. To address this question, we utilized a low-dose of i.c.v. Ang II that does not increase blood pressure but still induces the expected dipsogenic response. We show that 6-week exposure to this low-lose i.c.v. Ang II (**Fig 4**), impairs learning in males and executive function in females in the absence of hypertension. Notably, tau phosphorylation (**Fig 3**) and gliosis (**Fig 2**) were evident prior to cognitive deficits (**Fig 1**); suggesting that these processes may contribute to cognitive decline. The temporal relationship between neuroinflammation and tau phosphorylation, and whether these are working independently or synergistically to promote cognitive decline, remains unresolved and warrants further investigation. Collectively, these findings support the hypothesis that central Ang II signaling can initiate AD-pathological processes independent of blood pressure elevation to promote cognitive decline.

Although acute pharmacologic exposure to Ang II selectively impaired learning in males and nest building in females, chronic genetic activation of brain RAS in sRA mice produced genotype-specific deficits rather than sex-specific deficits across both behavioral domains (**Fig 5**). This divergence suggests that chronic hypertension amplifies central Ang II mediated cognitive dysfunction, resulting in broader cognitive impairment. Consequently, distinguishing the independent actions of Ang II signaling from hypertension may be critical to identifying the sex-specific mechanisms of cognitive decline.

Ang II induced tau phosphorylation at multiple sites, including S199, S202, T205, and T231, which are considered early initiators of tau pathology;^28^ suggesting that Ang II can initiate tau phosphorylation across the sexes. Interestingly, female Ang II mice demonstrated an increase in tau phosphorylation in the cortex and hippocampus without detectable activation of the selected AD-relevant kinases we examined. This finding highlights an important limitation of the present study, as we assessed only a subset of the numerous kinases capable of phosphorylating tau. Other tau-directed kinases not evaluated here may contribute to the observed increase in tau phosphorylation.^34^ Alternatively, enhanced tau phosphorylation may reflect impaired dephosphorylation rather than sustained kinase activation. For example, reduced protein phosphatase 2A activity, a major regulator of tau dephosphorylation, could shift the balance toward tau hyperphosphorylation without detectable changes in upstream kinase signaling.^35^ However, studies linking Ang II exposure to reduced PP2A activity remain limited to the periphery,^36^ identifying a need for further exploration in the brain. Certainly, these findings are consistent with previous literature demonstrating sex-specific regulation of tau pathology,^37^ yet the direct mechanisms whereby sex hormones interact with Ang II to influence tau pathology remain poorly understood and highlight a critical knowledge gap.

Surprisingly, despite life-long elevation of brain Ang II, neither male nor female sRA mice exhibited comparable tau phosphorylation to that of i.cv. Ang II treated mice. It is possible that sRA mice initiated compensatory mechanisms to counteract the deleterious effects of the chronic, life-long elevation in brain Ang II. Indeed, microtubule-associated proteins in the brain are highly susceptible to compensatory mechanisms, as described in tau deficient mice, which have no discernable deficits despite the absence of tau protein.^38,39^

Both male and female Ang II mice exhibited microglial reactivity in the cortex, and neuroinflammation can itself drive cognitive deficits.^40^ Thus, the present study does not determine whether the cognitive deficits observed in response to i.c.v. Ang II are driven by the increased phosphorylation of tau or the increase in microgliosis, and this remains an area of active investigation. Interestingly, astrocyte reactivity was selectively elevated only in female mice exposed to acute i.c.v. Ang II. Given the well-established sex differences in neuroimmune signaling, it is possible that the selective activation of astrocytes in the hippocampus reflects a larger mechanism linking female vulnerability to tauopathy and cognitive decline. Our interpretation is limited, however, due to the inability to quantify GFAP^+^ cells in the cortex overlying the hippocampus which minimally expressed GFAP, the fact that wildtype mice do not develop neurofibrillary tangles (tauopathy), and the observation that chronic brain RAS activation in sRA mice did not recapitulate this female-specific astrogliosis. Consequently, whether this sex-specific increase in astrocyte reactivity in response to Ang II is unique to the hippocampus or reflects a multi-region neuroinflammatory profile in female mice remains to be examined.

In conclusion, our findings support a mechanism whereby brain Ang II induces tau hyperphosphorylation, neuroinflammation, and cognitive deficits independent of blood pressure elevation. While this study did not originally set out to identify sex differences in the effects of brain RAS activation, the consistent identification of sex-specific responses to Ang II exposure underscores the need to more completely study the consequences and complexities of brain RAS activation. Collectively, these findings expand our understanding of how central Ang II signaling contributes to neurodegenerative processes and establishes a foundation for future investigations into sex-specific mechanisms linking Ang II signaling to cognitive decline.

## NONSTANDARD ABBREVIATIONS AND ACRONYMS

AD: Alzheimer’s disease
Ang II: angiotensin II
ARB: angiotensin II receptor blocker
AT1R: angiotensin II type 1 receptor
CDK5: cyclin-dependent kinase 5
CTX: cortex
GFAP: glial fibrillary acidic protein
GSK3β: glycogen synthase kinase 3-beta
HPC: hippocampus
Iba1: ionized calcium-binding adaptor molecule 1
i.c.v.: intracerebroventricular
s.c.: subcutaneous
WT: wild-type

