## Supplement for "Ang II i.c.v. induces tau phosphorylation, gliosis, and cognitive decline"

### METHODS

#### Behavior

In the final week of the experiment, mice underwent a battery of behavior tests selected to test specific cognitive domains and performed from least to most aversive; spatial working memory (Y-maze), recognition memory (Novel Object Recognition), spatial learning and memory (Barnes Maze), and executive function/ability to perform activities of daily life (Nest building). Mice were transferred to the Vanderbilt University Neurobehavior Core the day before the start of behavior tests, where they were housed for the remainder of the experiment. Behavior tests were performed on consecutive days at approximately the same time during the light cycle. At the start of behavior testing, mice were allowed to acclimate for 1 hour in a dimly lit antechamber, individually assessed in the testing room, then returned to their home cage. Behavior testing was recorded using an overhead camera connected to a computer for analysis by AnyMaze software (Stolting). All behavior apparatuses were cleaned before and after each animal with Peroxigard.

##### *Y-Maze*

Spatial working memory was assessed by spontaneous alternation behavior in a Y-maze apparatus. The testing apparatus was constructed of plexiglass and consisted of three identical arms (L: 35 cm x W: 5 cm) radiating from a central junction to form a “Y” shape. The three arms were designated either A, B, or C. Mice were placed in the designated start arm (arm A) of the Y-maze and allowed to freely explore the Y-maze for 5 minutes before being returned to their home cage. AnyMaze software was used to automatically count a single arm entry when more than 85% of the mouse’s body was in any given arm. Arm entry sequence and total number of arm entries were used to calculate Percent Spontaneous Alternations as:

$$Spontaneous\ Alterantions = \left(\frac{Number\ of\ Successful\ Spontaneous\ Alternations}{Number\ of\ Possible\ Spontaneous\ Alternations}\right) * 100$$

##### *Novel Object Recognition*

The novel object recognition testing box was made of plastic (L: 40 cm x W: 40 cm x H: 40 cm). Identical and novel objects were chosen such that they differed in size, shape, and color, while also providing high contrast between the object and mouse coat color for automated analysis with AnyMaze. During habituation (day 1), mice were individually placed into a testing box and allowed to explore freely for 5 minutes. On day 2, mice were familiarized with two identical objects positioned in opposite corners of the testing box, each located 10 cm from the adjacent walls, for 5 min. After a one-hour intersession interval, one of the identical objects was replaced with a novel object. Mice were then returned to the testing box and allowed to interact with both the familiar and novel objects for 5 minutes. For automated quantification of object investigation times, individual investigation zones were drawn around the familiar and novel objects in AnyMaze. An investigation perimeter (30 mm) was selected such that 80% of the mouse’s head must be within the zone and oriented towards the object. A minimal investigation time of 5 s for both familiar and novel objects combined during testing was required to calculate a Discrimination Index. Object investigation times were quantified using AnyMaze software. Automated tracking outputs were reviewed for quality control, and videos with inaccurate investigation detection were manually scored by a blinded experimenter.

$$Discrimination\ Index = \left(\frac{Time\ investigating\ Novel\ Object - Time\ investigating\ Familiar\ object}{Time\ investigating\ Novel\ Object + Time\ investigating\ Familar\ Object}\right)$$

#### *Barnes Maze*

The Barnes maze consisted of an open circular platform with 12 evenly spaced holes around the perimeter. One hole was designated the target hole and equipped with an escape chamber, whereas all the other holes were closed. The room was brightly lit with overhead lighting and a static noise machine calibrated to 80 dB as aversive stimuli during testing. Visual cues consisted only of objects found in the room e.g. room doors, electrical outlets, camera railing. The testing paradigm consisted of 3 acquisition days with 3 trials per day during which the escape chamber remained in a fixed location, followed by a probe trial on the final day where the escape chamber was removed. At the start of each acquisition trial, mice were placed in a covered starting cube at the center of the maze. The static noise machine was turned on just prior to removing the starting cube from the maze. Mice were then allowed to explore the maze for a maximum of 3 minutes or until they entered the escape chamber. Mice that did not enter the escape chamber during the acquisition trials were guided to and placed into the escape chamber. All mice remained in the escape chamber for 15 s at the end of each trial prior to returning to their home cage. Mice were allowed an intertrial interval of one hour before starting the next trial. Learning performance was quantified as latency to first investigation of the target hole (primary latency) and latency to enter the escape chamber (escape latency). On the final day of the experiment, mice were allowed to explore the maze for 1.5 minutes during the probe trial. Spatial memory retention was analyzed as the percentage of time spent in the quadrant of the maze where the escape hole had previously been located and path length before first investigation of the escape hole.

$$Time\ in\ Target\ Quadrant\ (\%) = \left(\frac{Time\ in\ Target\ Quadrant\ (s)}{Total\ Test\ Time\ (90\ s)}\right) * 100$$

#### *Nest Building*

To assess species-typical nesting behavior, 5 g of nesting material (nestlet, Ancare) was placed in the center of a clean cage containing food and water. Mice were individually housed in these cages for one dark cycle within an upright incubator maintained at standard housing temperature, humidity, and light-dark cycle conditions. The following day, mice were returned to group housing in clean cages. Each cage was photographed, and nest quality was scored using the Deacon nesting scale (1-5). Any remaining untorn nestlet material was weighed and recorded. Nest composite scores (1-10) were calculated by adding the Deacon score (1-5) + torn nestlet material (0-5).

### SUPPLEMENTAL TABLES

**Supplemental Table 1.** List of primary antibodies and concentration dilutions used during Western blot (WB) and immunohistochemical (IHC) analysis of WT and sRA mice.

| Antibody | Company | Cat# | Use | Dilution |
|---|---|---|---|---|
| Tau Monoclonal Antibody (TAU-5) | ThermoFisher | MA5-12808 | WB | 1:1000 |
| Tau (Tau46) Mouse mAb | Cell Signaling | 4019S | WB | 1:1000 |
| Anti-Tau (phospho T181) antibody | Abcam | ab75679 | WB | 1:1000 |
| Anti-Tau (phospho S199) antibody | Abcam | ab4749 | WB | 1:1000 |
| Anti-Tau (phospho S202) antibody [EPR2402] | Abcam | ab108387 | WB | 1:1000 |
| Anti-Tau (phospho T205) antibody | Abcam | ab4841 | WB | 1:1000 |
| Anti-Tau (phospho T231) antibody | Abcam | ab194815 | WB | 1:1000 |
| Anti-Tau (phospho S396) antibody [EPR2731] | Abcam | ab109390 | WB | 1:1000 |
| Anti-Tau (phospho S404) antibody [EPR2605] | Abcam | ab92676 | WB | 1:1000 |
| GSK-3β (3D10) Mouse mAb | Cell Signaling | 9832S | WB | 1:1000 |
| Phospho-GSK-3β (Ser9) (5B3) | Cell Signaling | 9323S | WB | 1:1000 |
| Purified Mouse Anti-GSK-3β (pY216) | BD Biosciences | 612312 | WB | 1:1000 |
| Anti Iba1 | Fujifilm Wako Chemical | 019-19741 | IHC | 1:500 |
| Anti-Glial Fibrillary Acidic Protein (GFAP) | Millipore Sigma | HPA056030 | IHC | 1:1000 |

**Supplemental Table 2.** List of secondary antibodies and concentration dilutions used during Western blot (WB) and immunohistochemical (IHC) analysis of WT and sRA mice.

| Antibody | Company | Cat# | Use | Dilution |
|---|---|---|---|---|
| Peroxidase AffiniPure® Goat Anti-Rabbit IgG (H+L) | Jackson ImmunoResearch | 111-035-144 | WB | 1:1000 |
| Peroxidase AffiniPure® Goat Anti-Mouse IgG (H+L) | Jackson ImmunoResearch | 115-035-146 | WB | 1:1000 |
| Alexa Fluor® 488 AffiniPure® Donkey Anti-Rabbit IgG (H+L) | Jackson ImmunoResearch | 711-545-152 | IHC | 1:1000 |
| Fluorescein (FITC) AffiniPure® Donkey Anti-Rabbit IgG (H+L) | Jackson ImmunoResearch | 711-095-152 | IHC | 1:1000 |

### SUPPLEMENTAL FIGURES

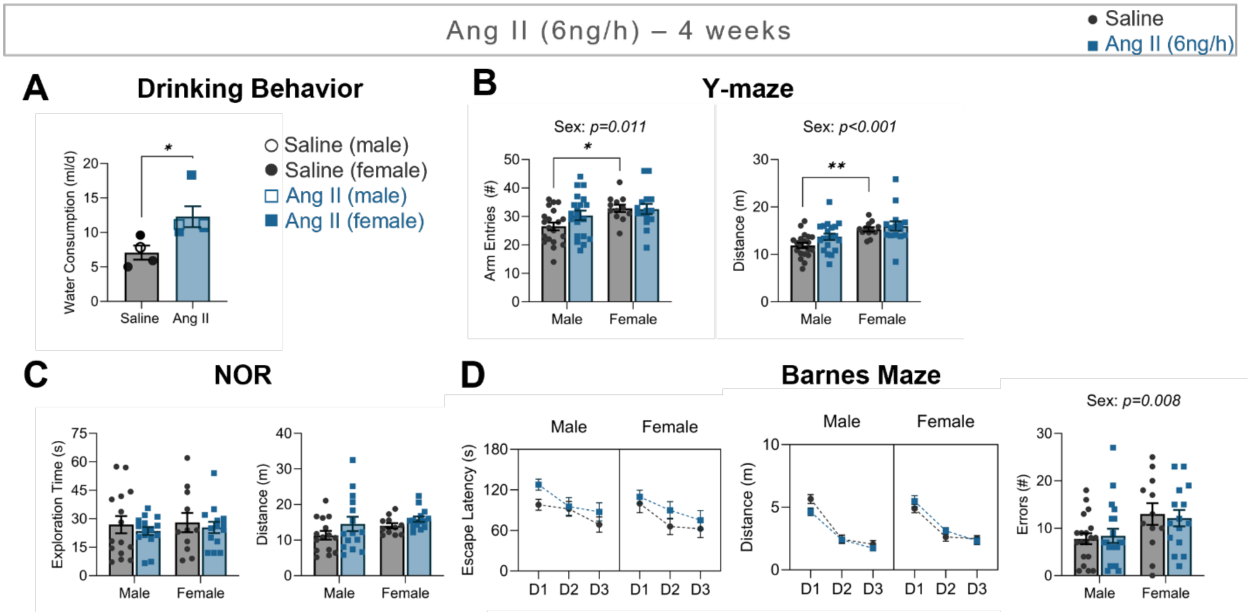


**Supplemental Figure 1. Low dose Ang II i.c.v. does not impair locomotor or exploratory behavior.** A) Average daily rate of water consumption. Drinking behavior was recorded for two weeks after pump implant. Each point represents one cage of 3 mice. B) Arm entries and distance traveled during Y-maze. C) Total time exploring familiar and novel objects and distance travelled during Novel Object testing. D) Escape latency and distance travelled during Barnes maze acquisition and number of non-target hole investigations (Errors) during probe trial. All graphs are mean ± SEM. P-values for panels A, B, C, and D (Errors) were determined by Two- Way ANOVA (Sex × Treatment) with Bonferroni posthoc test. P-values for panels D (Escape Latency and Distance) were determined by Three-Way ANOVA (Sex × Treatment× Time) with Tukey posthoc test. Males: n = 20 saline, 20 Ang II; females: n = 12 saline, 15 Ang II.

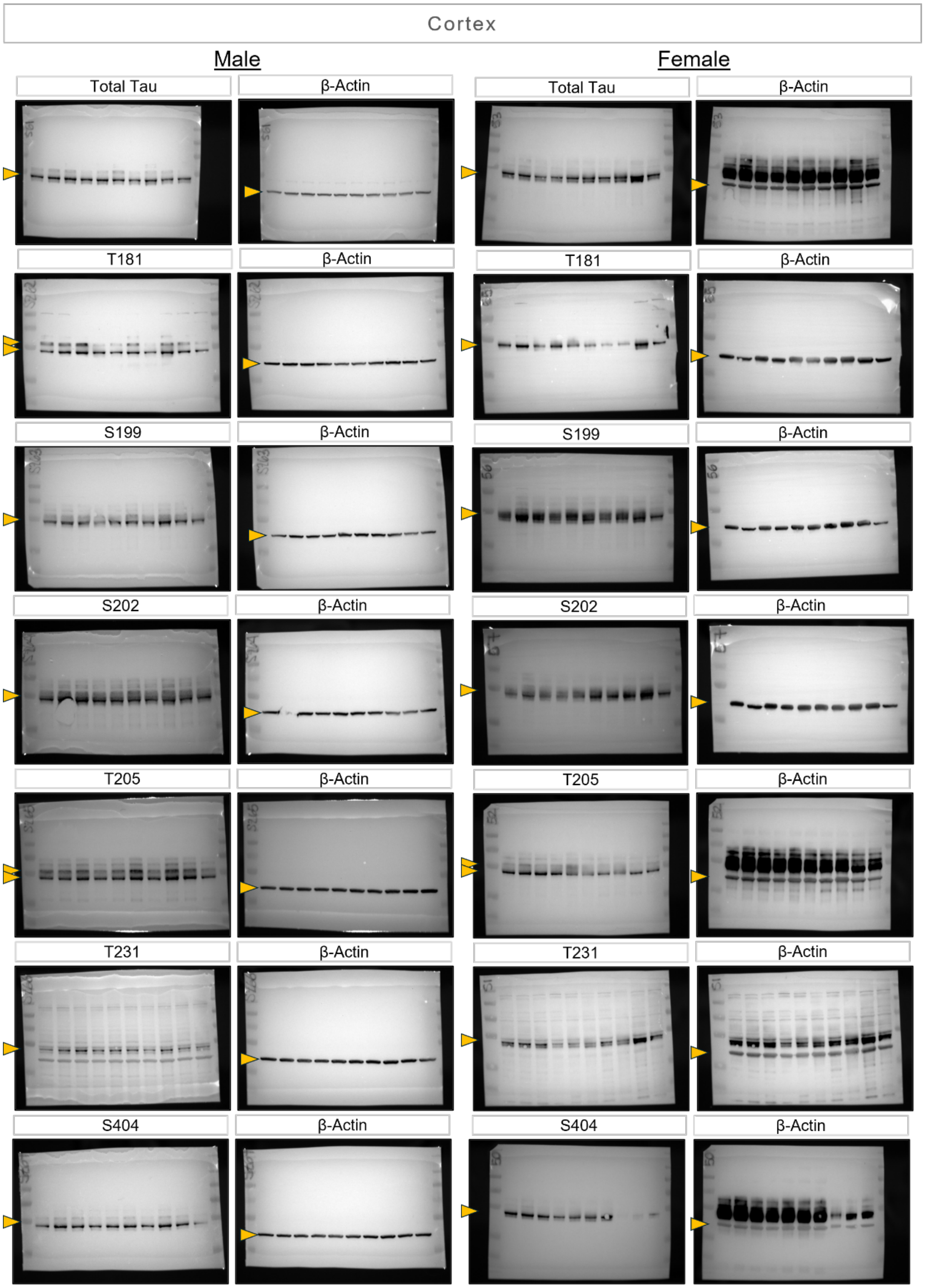


**Supplemental Figure 2.** Raw Western blot images probing for pTau in the cortex of male and female, saline or Ang II mice. All blots show pTau (*left*) and β-Actin (*right*).

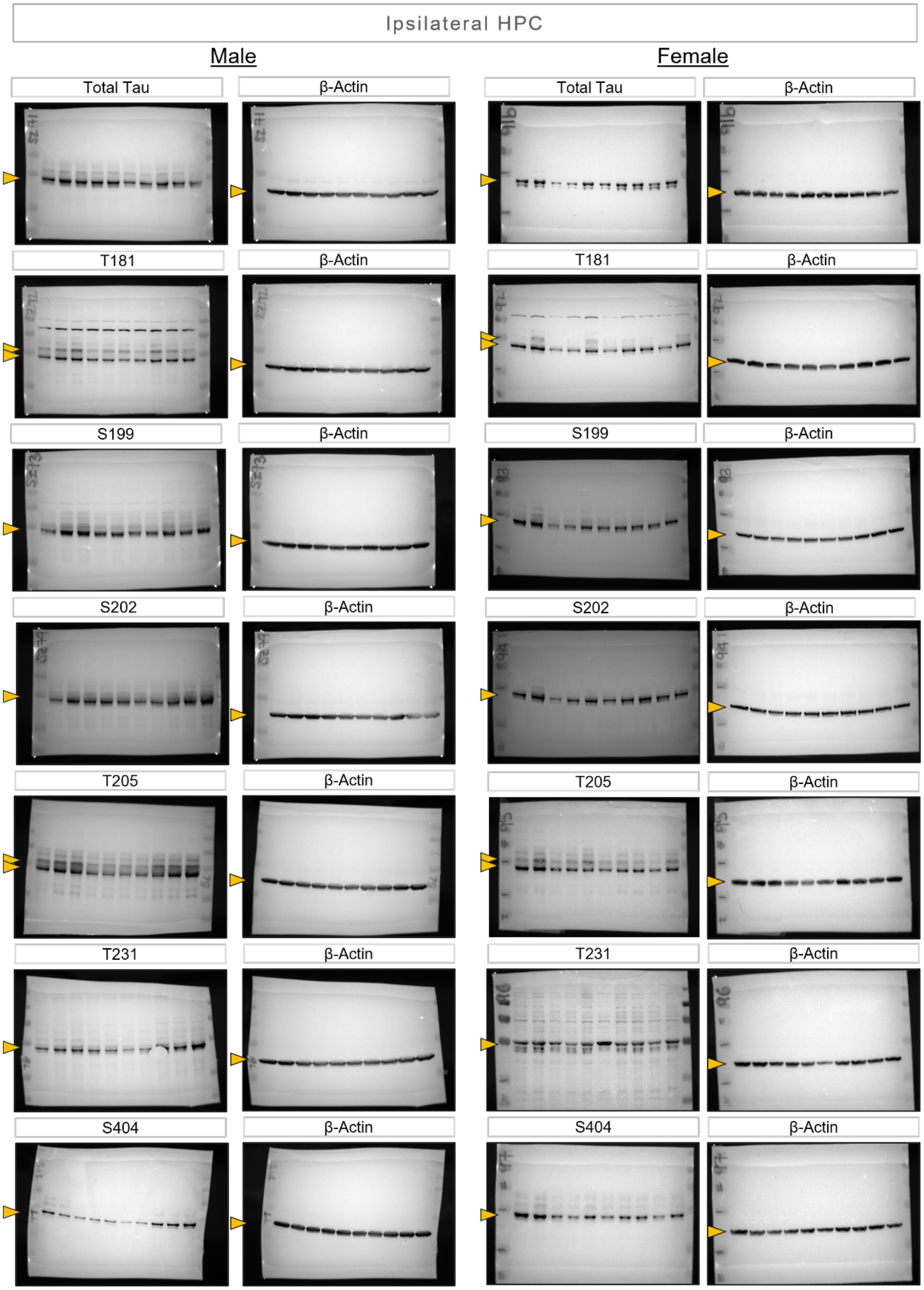



**Supplemental Figure 3.** Raw Western blot images probing for pTau in the ipsilateral hippocampus (HPC) of male and female, saline or Ang II mice. All blots show pTau (*left*) and their respective β-Actin (*right*).

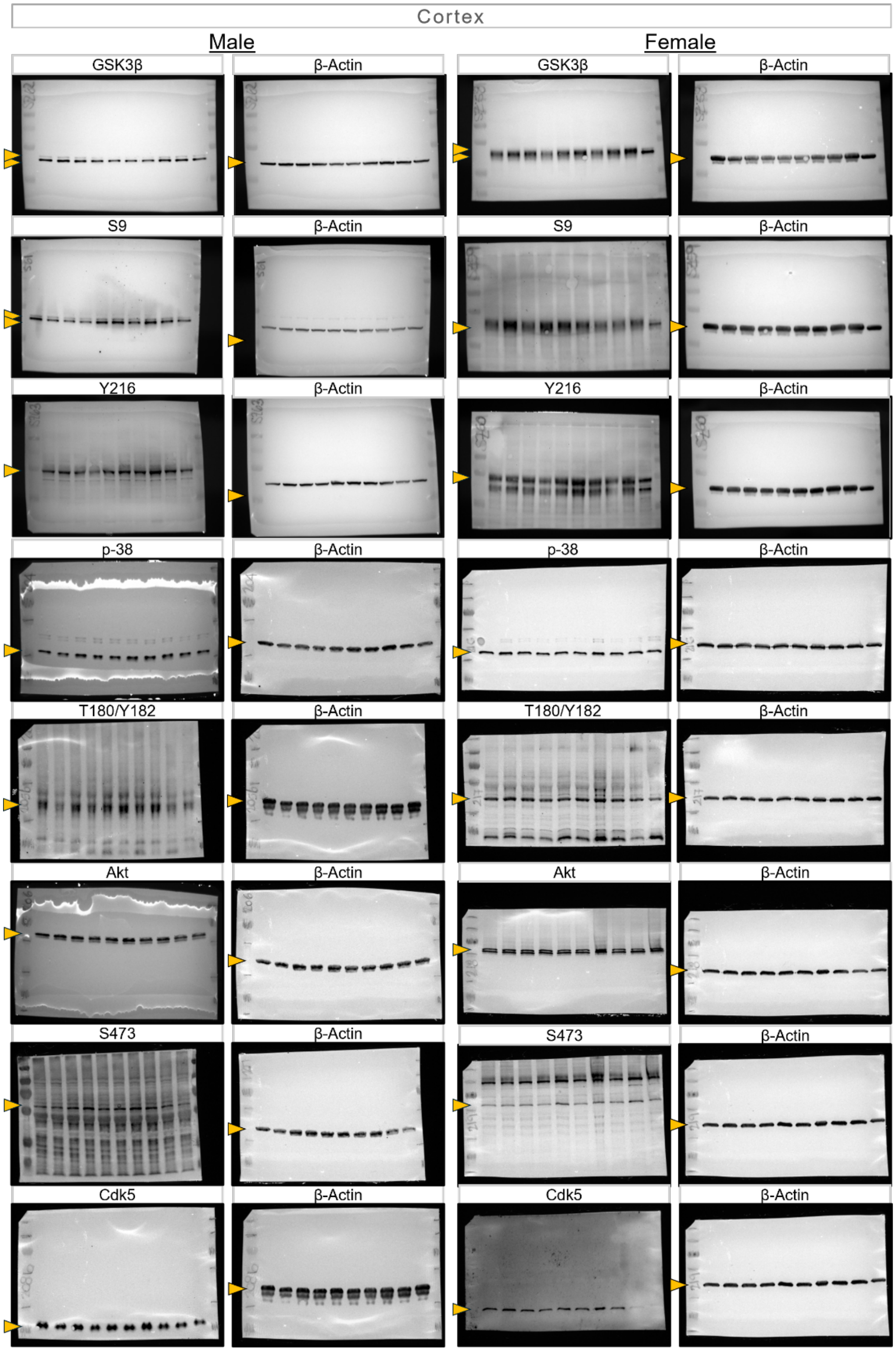



**Supplemental Figure 4.** Raw Western blot images probing for kinases in the cortex of male and female, saline or Ang II mice. All blots show kinase (*left*) and their respective β-Actin (*right*).

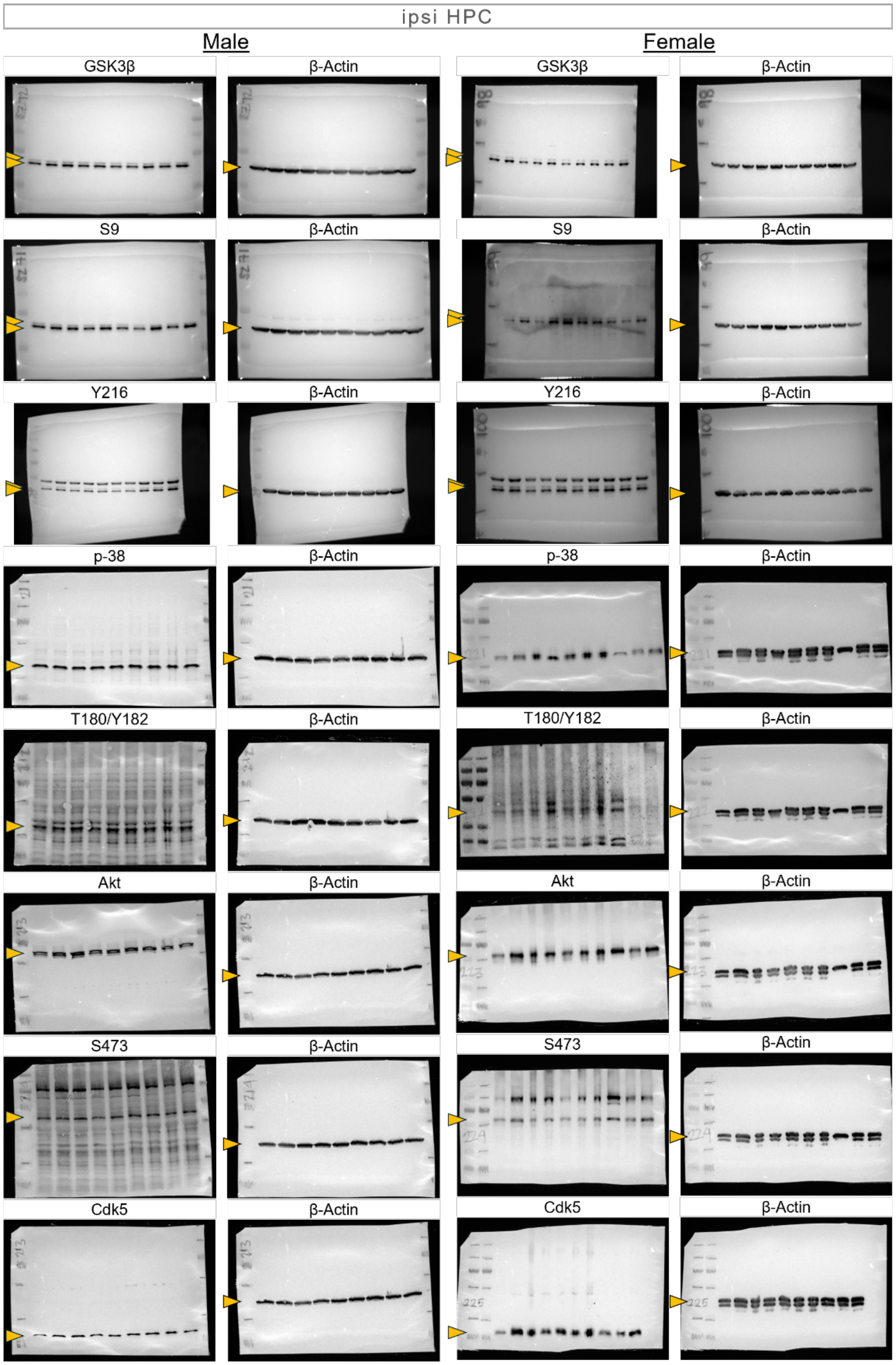


**Supplemental Figure 5.** Raw Western blot images probing for kinases in the ipsilateral hippocampus (HPC) of male and female, saline or Ang II mice. All blots show kinase (*left*) and their respective β-Actin (*right*).

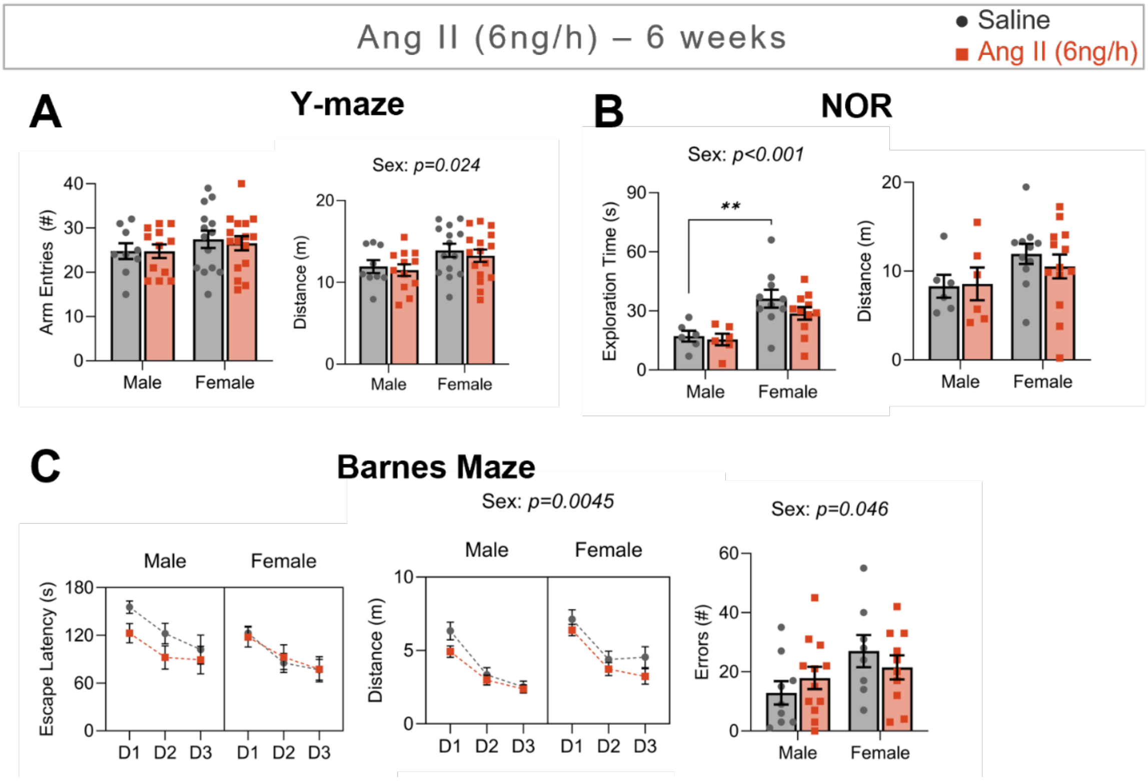



**Supplemental Figure 6. Prolonged exposure to low dose Ang II i.c.v. does not impair locomotor or exploratory behavior.** A) Arm entries and distance traveled during Y-maze. B) Total time exploring familiar and novel objects and distance travelled during Novel Object testing. C) Escape latency and distance travelled during Barnes maze acquisition, and number of non-target hole investigations (Errors) during probe trial. All graphs are mean ± SEM. P-values for panels A, B, C (*right*) were determined by Two- Way ANOVA (Sex × Treatment) and Bonferroni posthoc test. P-values for panels C (*left and middle*) were determined by Three-Way ANOVA (Sex × Treatment× Time).

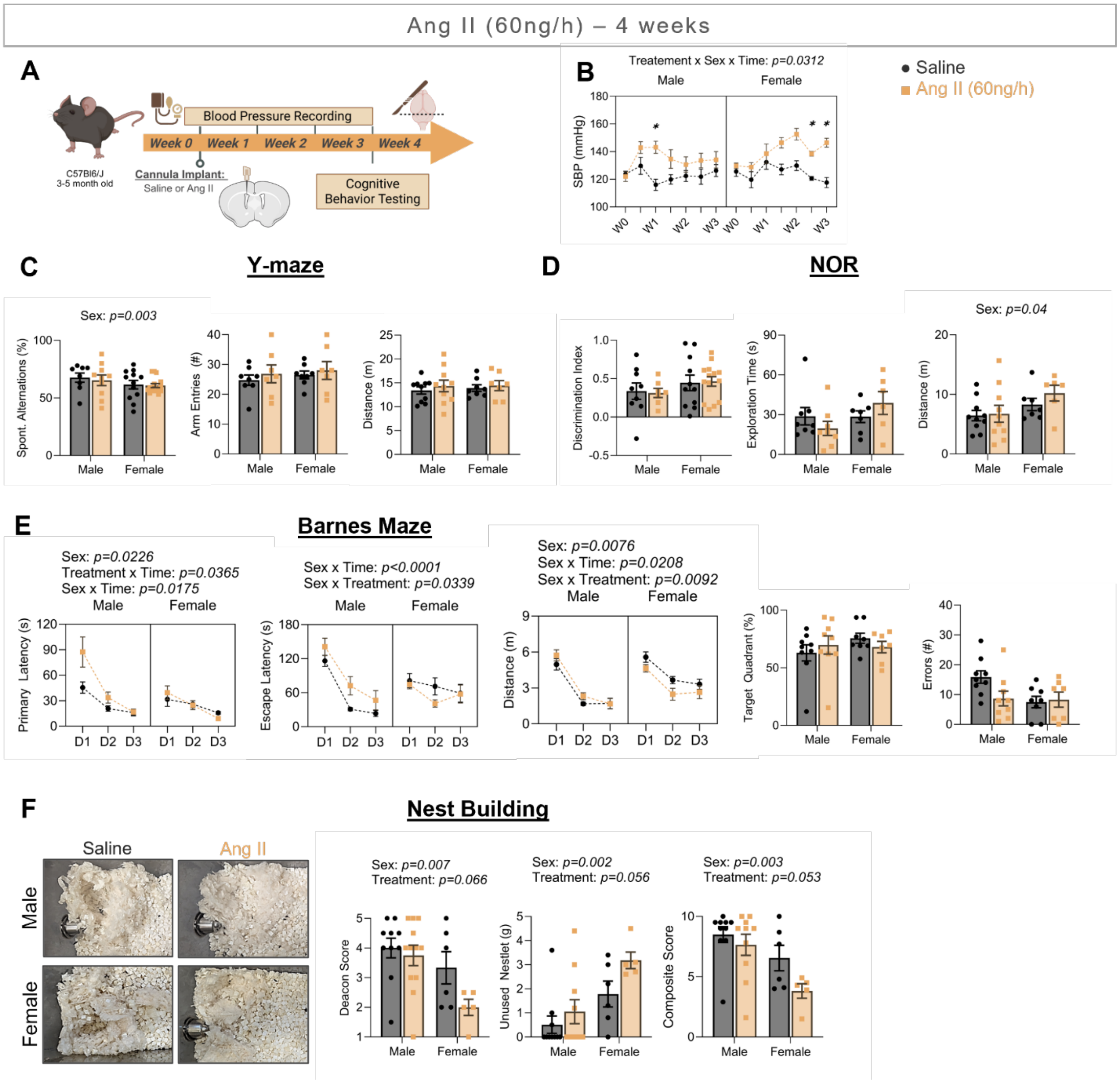



**Supplemental Figure 7. High dose Ang II i.c.v. induces sex-specific cognitive deficits.** A) Experimental timeline. Male and female C57BL/6 mice received either saline or high dose Ang II (60ng/h) via i.c.v. osmotic minipumps for 4-weeks B) SBP was elevated for both male and female Ang II mice. C) No change to spontaneous alternations, the number of arm entries, and distance traveled during Y-maze. D) Discrimination index, total time exploring familiar and novel objects, and distance traveled did not change. E) No change to primary latency, escape latency, or distance during Barnes maze acquisition. During the probe phase, no differences were detected for time in the target quadrant or errors. F) Example nest images. Nest building score, untorn nestlet, and composite score were affected by sex. All graphs are mean ± SEM. P-values for panels C, D, E (Target Quadrant and Errors), and F were determined by Two- Way ANOVA (Sex × Treatment). P-values for panels B and E (Primary Latency, Escape Latency, Distance), were determined by Three-Way ANOVA (Sex × Treatment × Time). Males: n = 10 saline, 9 Ang II; females: n = 8 saline, 7 Ang II.

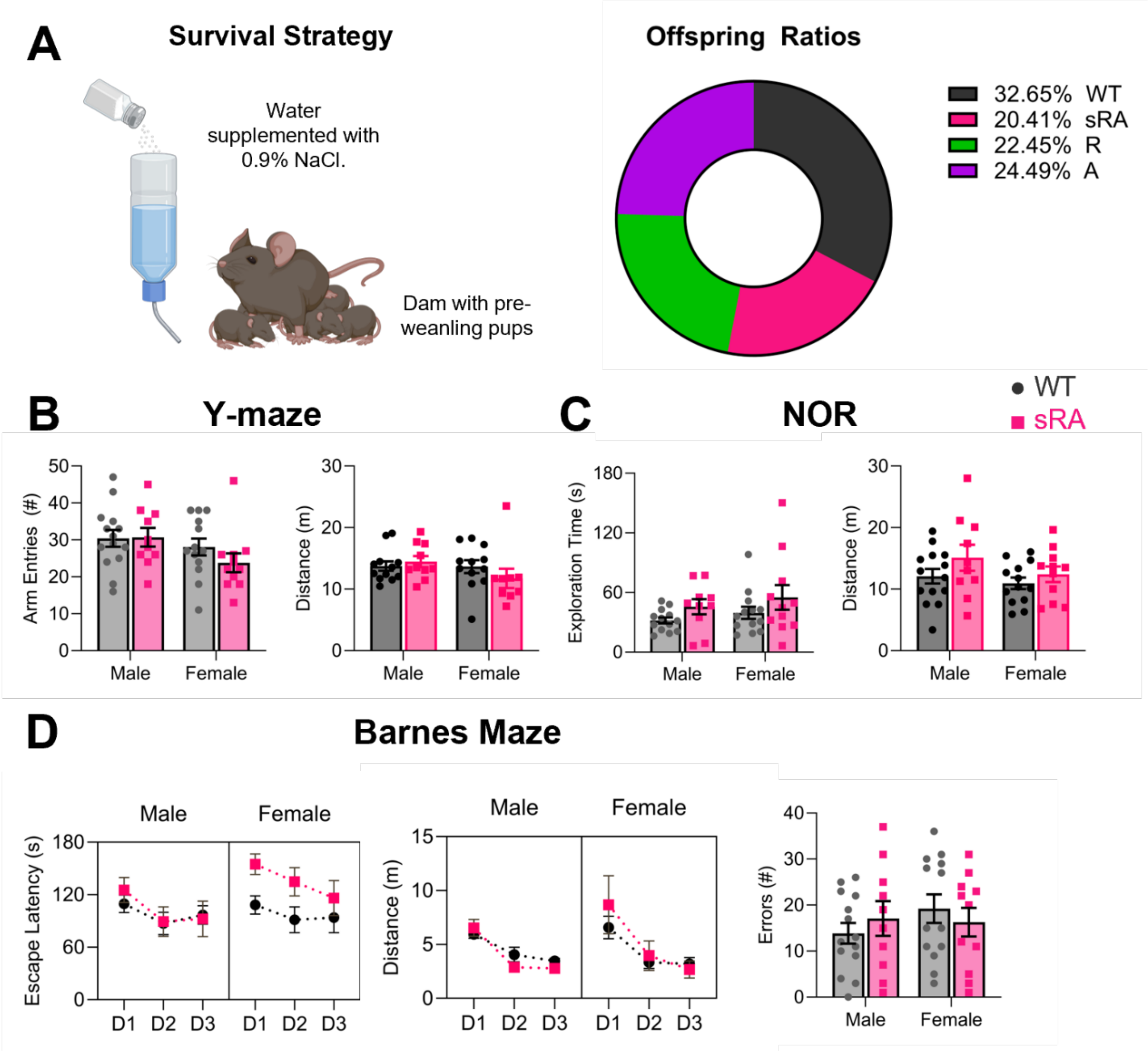


**Supplemental Figure 8. Double transgenic sRA mice do not demonstrate exploratory or locomotor deficits.** A) Graphic depicting a dam with pre-weanling pups offered optional 0.9% NaCl in drinking water as an intervention to combat low serum sodium. This intervention increased survival of double transgenic mice and restored genotype distribution to expected ratios. B) Arm entries and distance traveled during Y-maze. C) Total time exploring familiar and novel objects and distance travelled during Novel Object testing. D) Escape latency and distance travelled during Barnes maze acquisition, and number of non-target hole investigations (Errors) during probe trial. All graphs are mean ± SEM. P-values for panels B, C, and D (*right*) were determined by Two- Way ANOVA (Sex × Treatment). P-values for panels C (*left and middle*) were determined by Three-Way ANOVA (Sex × Treatment× Time).

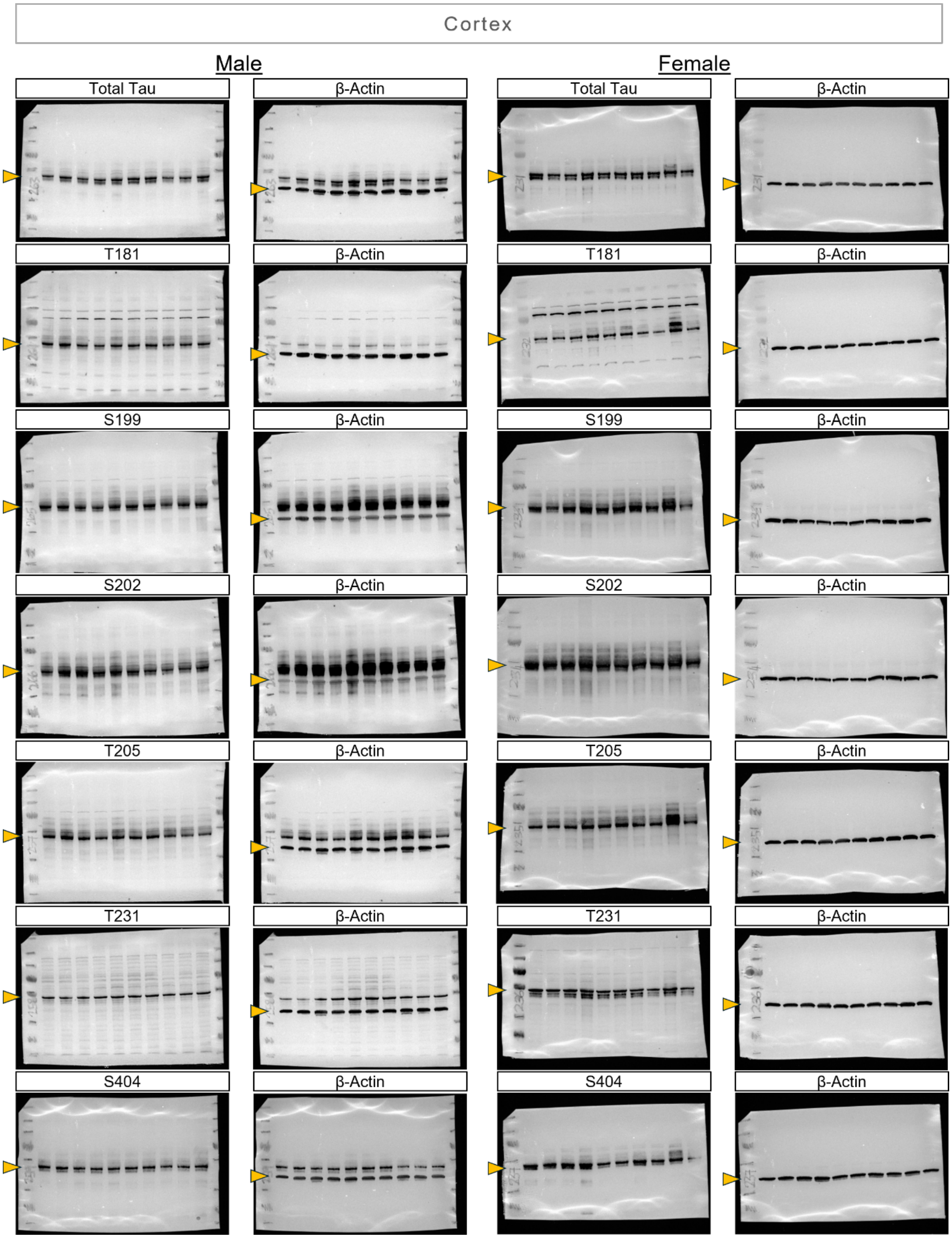


**Supplemental Figure 9.** Raw Western blot images probing for pTau in the cortex of male and female, WT and sRA mice. All blots show pTau (*left*) and their respective β-Actin (*right*).

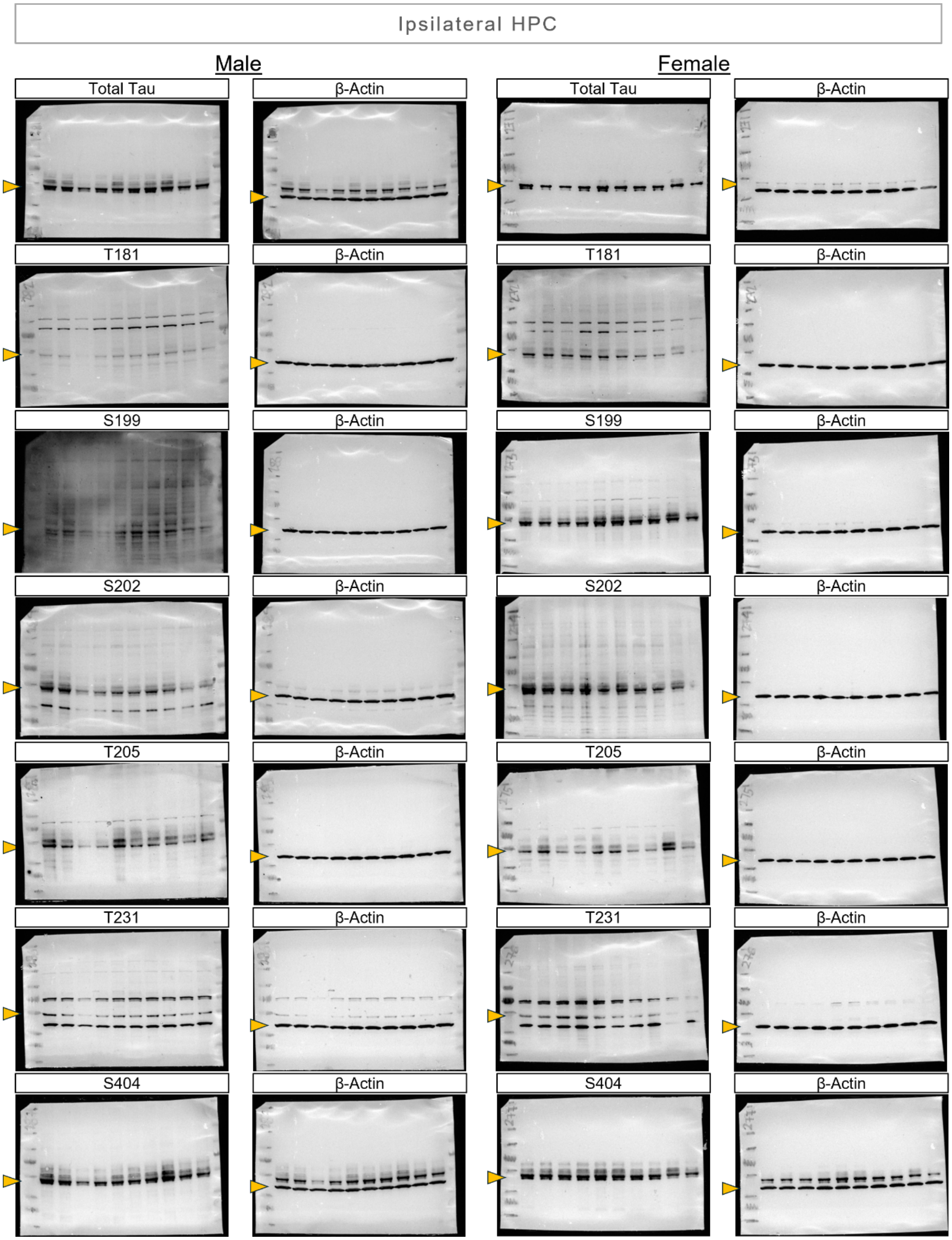


**Supplemental Figure 10.** Raw Western blot images probing for pTau in the HPC of male and female, WT and sRA mice. All blots show pTau (*left*) and their respective β-Actin (*right*).
